# Integrating spatial multi-omics through adaptive microenvironment weighting with SIGMA

**DOI:** 10.64898/2026.12.14.773525

**Authors:** Linping Wang, Zizhen Yang, Yuqi Cai, Yichen Liu, Chunhao Yang, Siyu Yang, Xintong Wen, Huiling Liu, Li C. Xia

**Author notes:** Correspondence: Huiling Liu; Li C. Xia. Author contact: Linping Wang.

## Abstract

Spatial multi-omics technologies jointly profile complementary molecular layers within tissues, enabling integrated characterization of cellular heterogeneity and tissue organization. Recent computational advances have extended integration from paired measurements to mosaic datasets. Local microenvironments provide essential context for interpreting molecular profiles, yet their contribution can vary across modalities and tissue sections. Here, we propose SIGMA (**S**patial multi-omics **I**nte**g**ration via **M**icro-environment **A**daptation), a framework that uses a trend-preserving randomized reference to adaptively balance spot-specific signals with microenvironmental context. SIGMA integrates the resulting representations within a multimodal variational autoencoder using product-of-experts fusion and alignment across modalities and sections. We show that adaptive microenvironmental weighting improves spatial domain recovery in simulated and lymph-node datasets. In lymph-node sections, SIGMA also imputes missing RNA and protein profiles. In a mosaic dataset comprising eight mouse embryonic sections profiled across six modalities, SIGMA resolves subdomains in the hindbrain and developing spine. Applied to adult mouse brain spatial RNA–Hi-C data, SIGMA delineates the CA1–CA3 domains of the hippocampal pyramidal cell layer, including both atlas-defined CA2 segments, with support from subfield-enriched molecular signatures.

## Introduction

Tissue organization and function depend on coordinated molecular regulation and the spatial arrangement of diverse cell types [1,2]. Spatial multi-omics technologies enable joint profiling of complementary molecular layers within native tissues, linking cellular states to their spatial context [2]. Platforms such as DBiT-seq [3], SM-Omics [4] and spatial CITE-seq [5] combine RNA and protein measurements, while spatial epigenome–transcriptome assays [6] extend co-profiling to chromatin accessibility and histone modifications. More recently, spatial-Mux-seq [7] and Spatial Hi-C-RNA [8] have expanded these capabilities to multiplexed chromatin profiling and three-dimensional genome organization, respectively. Joint analysis of these complementary measurements can reveal regulatory relationships and tissue heterogeneity that individual modalities may not fully resolve [2,6,7]. Realizing this potential requires computational integration that reconciles heterogeneous measurements while retaining shared biological structure and modality-specific information [2,9].

Spatial multi-omics integration has primarily focused on vertical integration of paired modalities measured at the same tissue locations, with recent advances addressing the more complex mosaic setting. For vertical integration, graph-based approaches predominate, incorporating spatial information through neighborhood graphs that guide molecular representation learning [10,11,12,13,14,15,16]. Representative methods include SpatialGlue [10], which combines spatial and molecular-feature graphs through dual-attention fusion, and SpaMV [13], which uses spatial graph-based variational modeling to distinguish shared and modality-specific variation. An alternative route models spatial dependence probabilistically: spaMultiVAE [17] incorporates Gaussian-process spatial priors into a variational autoencoder, while MEFISTO [18], a general framework for spatially or temporally structured multi-omics, combines factor analysis with Gaussian-process priors over latent factors. Beyond paired data, mosaic integration must accommodate missing modalities while establishing cross-section correspondence through partially overlapping measurements. Single-cell methods such as scMoMaT [19], StabMap [20] and MIDAS [21] provide strategies for addressing this setting but were not originally designed to explicitly incorporate tissue spatial context. Recent method SpaMosaic [22] combines modality-specific graph learning with cross-section connections and contrastive alignment, whereas SpaMode [23] couples graph-based variational encoding with disentangled multimodal experts, multi-section regularization and missing-modality translation.

Alongside these advances, increasing attention has focused on the biological information encoded in cellular microenvironments, including local cellular composition and neighboring molecular profiles. Emerge [24] improves recovery of transcriptional variation within cell types by incorporating local cellular composition, while MESA [25] distinguishes niches with similar cellular compositions but different local protein and RNA profiles. CellNiche [26] learns microenvironment-aware representations from cell-centric spatial subgraphs through contrastive learning guided by spatial colocalization and molecular co-expression. Together, these studies highlight the complementary information that microenvironments provide beyond individual cellular profiles. Beyond neighborhood composition, BANKSY [27] explicitly captures local molecular abundance and angular asymmetry through neighborhood means and azimuthal Gabor features, respectively. Such descriptors offer a feature-based route to incorporating microenvironmental information before multimodal encoding, while keeping spot-specific and neighborhood signals as separately weighted components. This separation provides a basis for adapting the contribution of microenviroment information to each modality.

Here, we present **SIGMA** (**S**patial multi-omics **I**nte**g**ration via **M**icro-environment **A**daptation), a microenvironment-aware framework for flexible integration of spatial multi-omics data. Building on neighborhood feature augmentation [27], SIGMA calibrates a section-modality-specific mixing weight, *λ*^(*s,m*)^, by contrasting observed neighborhood dependence with a within-section randomized background, yielding representations that balance spot-specific and microenvironmental information. These adaptively weighted representations are then integrated within a multimodal variational autoencoder (MultiVAE) [28], where a product of experts (PoE) [29] combines modality-specific posterior distributions into a shared latent representation, complemented by alignment objectives that promote global distributional consistency, same-spot cross-modal correspondence and local cross-section alignment.

Evaluations on simulated and lymph-node datasets show that incorporating microenvironmental information improves spatial domain recovery, while missing-modality imputation extends SIGMA’s utility beyond integration. We next extend spatial multi-omics integration to the largely unexplored dimension of three-dimensional genome organization by incorporating spatial Hi-C alongside other omics. This integration enables SIGMA to reveal fine-grained tissue structures that competing methods do not clearly resolve, including CA1–CA3 domains along the hippocampal stratum pyramidale in the adult mouse brain, and hindbrain and spine subdomains in a complex mosaic dataset comprising eight mouse embryonic sections with six modalities. Together, these results demonstrate SIGMA’s flexibility across integration settings and its ability to resolve fine-scale tissue organization.

## Results

### Overview of SIGMA

SIGMA (**S**patial multi-omics **I**nte**g**ration via **M**icro-environment **A**daptation) is a microenvironment-aware framework for integrating spatial multi-omics data into a shared latent representation. It takes modality-specific molecular feature matrices and spatial coordinates as input, accommodating paired measurements within sections and partially overlapping modalities across sections. Inputs can represent gene expression, protein abundance, chromatin accessibility, histone modifications or three-dimensional genome features. Before multimodal integration, SIGMA uses adaptive micro-environment assembly (AMEA) to construct neighborhood-augmented features and balance spot-specific molecular information with local microenvironmental context (Fig. 1a).

**Fig. 1:**
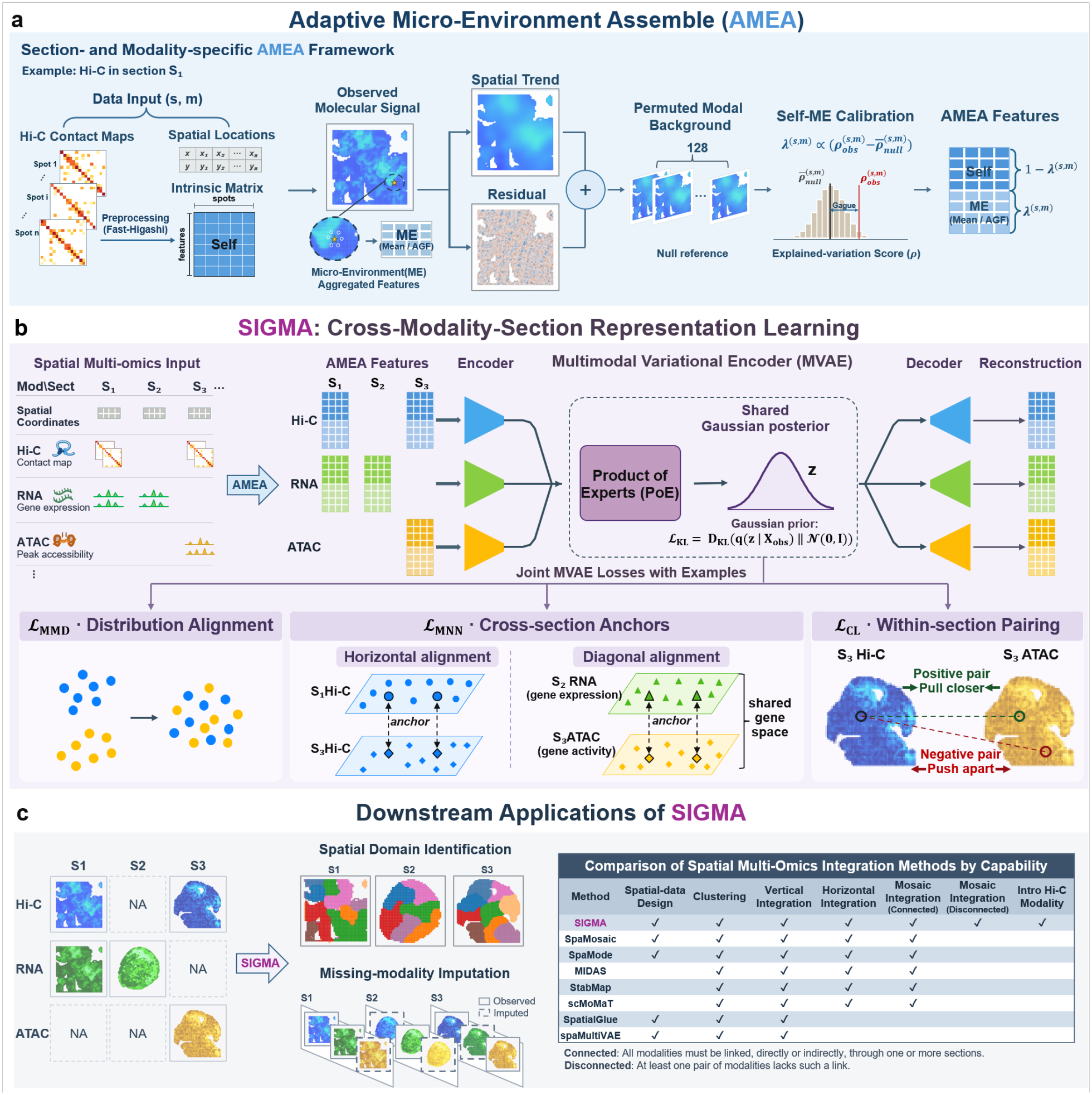
Overview of SIGMA. **a**, Adaptive micro-environment assembly (AMEA), illustrated using Hi-C contact maps and spatial coordinates from section *S*_1_. A trend-preserving randomized reference is used to calibrate the relative contributions of spot-specific molecular features (Self) and microenvironment features (ME). ME comprises the distance-weighted neighborhood mean (Mean) and the azimuthal Gabor feature (AGF). **b**, Cross-modality and cross-section representation learning using a multimodal variational autoencoder (MVAE). A product of experts (PoE) combines the available modality-specific Gaussian experts into a shared posterior. Joint training combines reconstruction and Kullback–Leibler (KL) regularization with maximum mean discrepancy (MMD) for distribution alignment, mutual nearest-neighbor (MNN) anchors for horizontal and diagonal alignment across sections, and contrastive learning (CL) for within-section pairing. **c**, Downstream applications, including spatial domain identification and missing-modality imputation, alongside a comparison of the capabilities of spatial multi-omics integration methods. Solid and dashed outlines indicate observed and imputed profiles, respectively.

To characterize this context, SIGMA supplements each spot’s own molecular features, termed Self, with two descriptors of the local microenvironment (ME), the distance-weighted neighborhood mean (Mean) and the azimuthal Gabor feature (AGF). Mean summarizes local molecular composition, and AGF captures angular heterogeneity through a rotation-invariant magnitude. These descriptors provide complementary information, as neighborhoods with similar average molecular profiles can exhibit different spatial arrangements. Within the microenvironment component, greater weight is assigned to Mean to prioritize local molecular composition, while AGF contributes complementary angular information.

SIGMA determines the overall microenvironment contribution by comparing observed self–neighborhood dependence with a trend-preserving randomized reference (Fig. 1a). For each section–modality block, a low-dimensional feature representation is decomposed into a fitted quadratic spatial trend and residual variation. The trend is held fixed while residual vectors are permuted among spots within the section, generating 128 reference datasets. Neighborhood representations and explained-variation scores are recomputed for each reference, yielding a reference score distribution. The observed score is compared with the mean reference score to quantify the positive excess in dependence over this randomized background. By retaining the fitted trend in the reference, this procedure calibrates local dependence against a background that preserves broad spatial gradients. The calibrated dependence is used to estimate a section–modality-specific mixing coefficient, *λ*^(*s,m*)^, allowing the balance between spot-specific and microenvironmental information to vary across modalities and tissue sections. This coefficient controls the relative contributions of Self and ME and weights the Self, Mean and AGF blocks to form the AMEA feature matrix.

For each modality, the resulting AMEA feature matrices are stacked across sections in which the modality is observed and reduced by principal component analysis using a shared basis (Fig. 1b). These spatially enhanced representations enter a multimodal variational autoencoder (MVAE), whose modality-specific encoders produce Gaussian expert distributions. A product of experts (PoE) combines the available experts according to their precision to construct a shared posterior, while modality-specific decoders reconstruct the observed input representations. To further align the modality-specific representations across different integration settings, SIGMA incorporates complementary constraints during joint training. Maximum mean discrepancy (MMD) reduces distributional discrepancies across modalities and sections, mutual nearest-neighbor (MNN) anchors connect molecularly similar spots across sections both within a shared modality (horizontal alignment) and across modalities through a shared gene space (diagonal alignment), and within-section contrastive learning (CL) aligns modalities observed at the same spot. After training, the fused posterior mean provides an integrated representation for spatial domain identification, and the available measurements can be used to impute missing molecular profiles (Fig. 1c). By constructing microenvironment features before multimodal representation learning, SIGMA provides a common workflow for exploring molecular heterogeneity and spatial organization across different assay combinations.

### SIGMA accurately recovers spatial domains across simulated vertical and mosaic integration settings

We evaluated SIGMA using simulated spatial multi-omics datasets under vertical and mosaic integration settings to assess domain recovery, the contributions of its individual components and robustness to incomplete modality coverage. The simulation designs are described in Supplementary Note 1 and Supplementary Tables 1, 2 and 3.

For vertical integration, we simulated paired RNA–ADT profiles containing three major domains and two challenging fine-scale domains: Fine A, a small localized domain distinguishable only in RNA, and Fine B, a narrow band-shaped domain distinguishable only in ADT. In the other modality, Fine A merged with Domain 1, whereas Fine B merged with Domain 3, creating complementary patterns that could not be fully resolved from either modality alone. We compared SIGMA with five state-of-the-art methods—SpaMode, SpaMosaic, MIDAS, SpatialGlue and spaMultiVAE. SIGMA recovered both fine-scale domains while preserving the overall spatial organization, whereas several benchmarked methods exhibited fragmented assignments, distorted boundaries or loss of the small domain (Fig. 2a). Supplementary Fig. S1 shows the native cluster assignments.

**Fig. 2:**
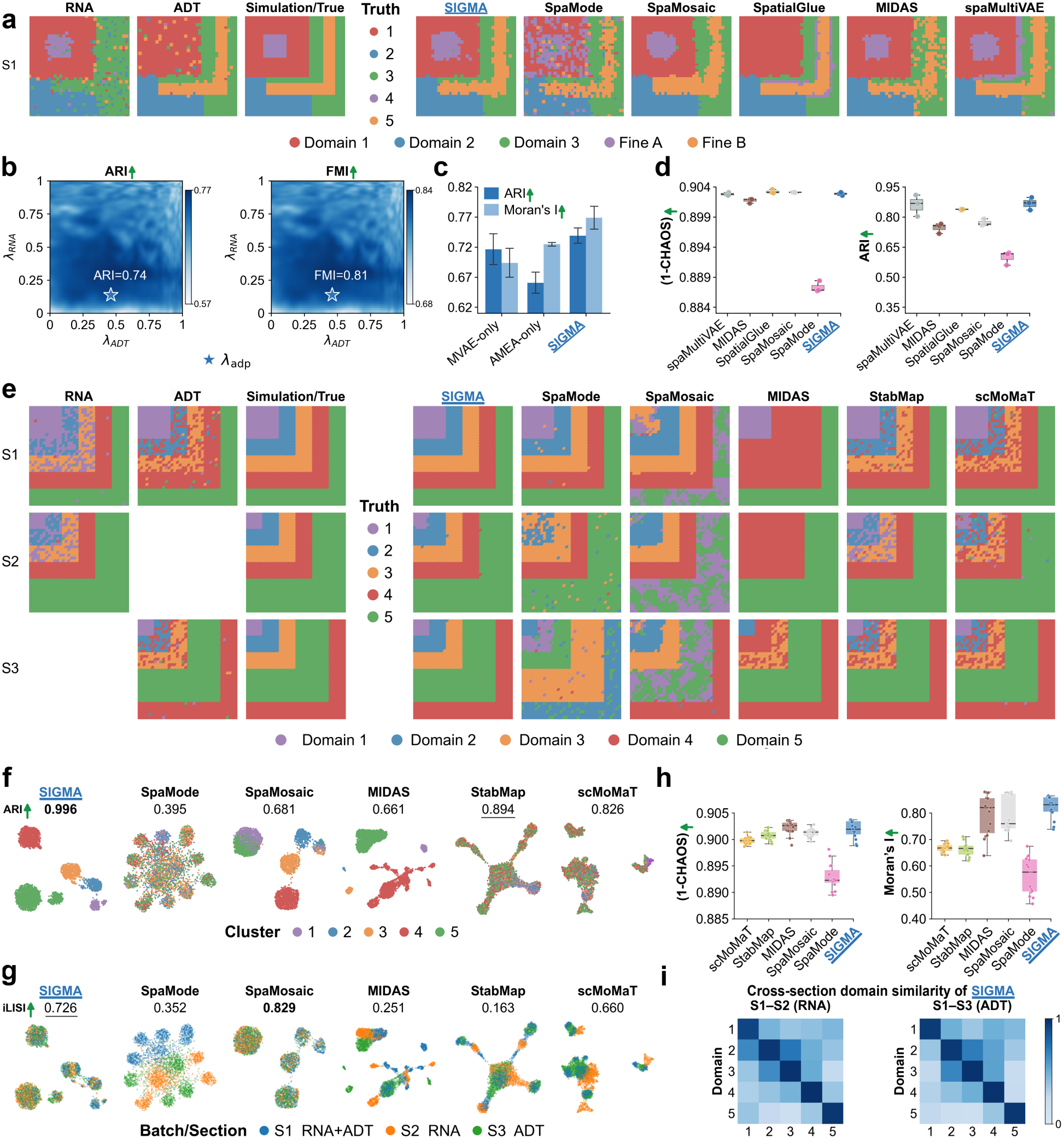
Benchmarking SIGMA on simulated spatial RNA–ADT datasets under vertical and mosaic integration settings. **a**, Spatial domains identified by SIGMA and five benchmarked methods in the paired RNA–ADT dataset, alongside unimodal clustering and ground-truth labels. The simulation contains three major domains and two fine-scale domains: Fine A, a small localized domain distinguishable only in RNA, and Fine B, a narrow band-shaped domain distinguishable only in ADT. **b**, ARI and FMI across combinations of fixed RNA and ADT microenvironmental weights. Stars indicate the adaptively estimated weights, *λ*_RNA_ = 0.137 and *λ*_ADT_ = 0.461.**c**, Ablation analysis comparing the complete SIGMA model with MVAE-only and AMEA-only variants, evaluated using ARI and Moran’s I.**d**, Comparison of spatial continuity and domain-recovery accuracy across methods in the vertical integration setting, evaluated using 1 − CHAOS and ARI, respectively.**e**, Spatial domains identified by SIGMA and five benchmarked methods in the mosaic simulation, alongside unimodal clustering and ground-truth labels. **f**, Integrated embeddings colored by ground-truth spatial domain, with ARI values shown above each plot.**g**, Integrated embeddings colored by section of origin, with iLISI values shown above each plot.**h**, Spatial continuity and autocorrelation across simulated datasets, evaluated using 1 − CHAOS and Moran’s I, respectively.**i**, Cross-section domain-similarity matrices for S1–S2 based on shared RNA representations and S1–S3 based on shared ADT representations.

SIGMA combines adaptive microenvironmental modeling through AMEA with multimodal integration through a variational autoencoder (MVAE). To evaluate adaptive microenvironmental weighting, we independently varied the RNA and ADT weights from 0 to 1 and assessed domain recovery using ARI and FMI. The adaptively estimated weights, *λ*_RNA_ = 0.137 and *λ*_ADT_ = 0.461, yielded an ARI of 0.7427 and an FMI of 0.8121 and lay within a high-performing region of the parameter landscapes (Fig. 2b), supporting effective modality-specific weighting without an exhaustive parameter search. We next performed ablation experiments to assess the contributions of AMEA and MVAE by comparing the complete framework with AMEA-only and MVAE-only variants. The full model achieved higher mean ARI and Moran’s I than either variant alone (Fig. 2c), supporting their complementary roles in accurate domain recovery and preservation of spatial organization. In comparisons with the benchmarked methods, SIGMA also achieved competitive spatial continuity, measured by CHAOS, and ranked among the top-performing methods for ARI (Fig. 2d). Extended weight-response metrics are shown in Supplementary Fig. S2. Supplementary Figs. S3 and S4 show the ablation and benchmark results for an independent simulation series (Supplementary Note 2).

We next assessed robustness under mosaic integration using spatial patterns generated following the ggblocks procedure of Townes and Engelhardt [30]. Five simulation conditions varied RNA dropout, spatial-signal strength and ADT background, with three independent random seeds per condition, yielding 15 datasets. Each dataset comprised one paired RNA–ADT section, one RNA-only section and one ADT-only section, containing five spatial domains. We benchmarked SIGMA against SpaMode, SpaMosaic, MIDAS, StabMap and scMoMaT. In the representative example, SIGMA closely recovered the ground-truth domains across all three sections, whereas several other methods exhibited domain merging, local fragmentation or inconsistent boundaries across sections (Fig. 2e).

The integrated embeddings corroborated these spatial observations. SIGMA produced well-separated domain clusters and achieved an ARI of 0.996, compared with 0.894 for the next-best method, StabMap (Fig. 2f). Coloring the embeddings by section revealed effective cross-section mixing within domains, with SIGMA achieving the second-best iLISI performance among the evaluated methods (Fig. 2g). Across the 15 simulated datasets, SIGMA maintained high 1 − CHAOS and Moran’s I values, supporting robustness to the tested variations in noise and spatial signal (Fig. 2h). Cross-section domain similarity matrices further showed clear diagonal dominance for both the RNA-linked S1–S2 comparison and the ADT-linked S1–S3 comparison, indicating consistent domain correspondence through different shared modalities (Fig. 2i). These results demonstrate that SIGMA preserves fine-scale spatial structures and enables accurate domain recovery across paired and mosaic integration settings. Supplementary Fig. S6 reports the full mosaic benchmark metrics, and the fixed-weight comparison is shown in Supplementary Fig. S7 and Supplementary Table 4 (Supplementary Note 3).

### SIGMA resolves lymph-node tissue domains and imputes missing modalities through mosaic integration of spatial transcriptomic and proteomic profiles

We then challenged SIGMA with a scenario representative of real-world mosaic integration analyses, using a lymph-node dataset comprising paired RNA–ADT (S1), RNA-only (S2) and ADT-only (S3) sections. This configuration requires reconciling section-specific variation and incomplete modality overlap while preserving closely interspersed tissue compartments. The paired section connects the single-modality sections within a shared representation. Compared with SpaMode, SpaMosaic, MIDAS, StabMap and scMoMaT, SIGMA recovered domains more consistent with the reference anatomy, particularly the medullary cords and sinuses, while preserving peripheral structures (Fig. 3a). Competing methods showed varying degrees of domain mixing or inconsistent assignments across sections. SIGMA achieved the highest ARI among the compared methods while maintaining competitive batch mixing and spatial coherence, as assessed by iLISI, Moran’s I and 1 − CHAOS (Fig. 3b and Supplementary Fig. S8). Supplementary Fig. S9 shows the native cluster assignments and section mixing, and Supplementary Fig. S10 shows marker profiles in the reference domains.

**Fig. 3:**
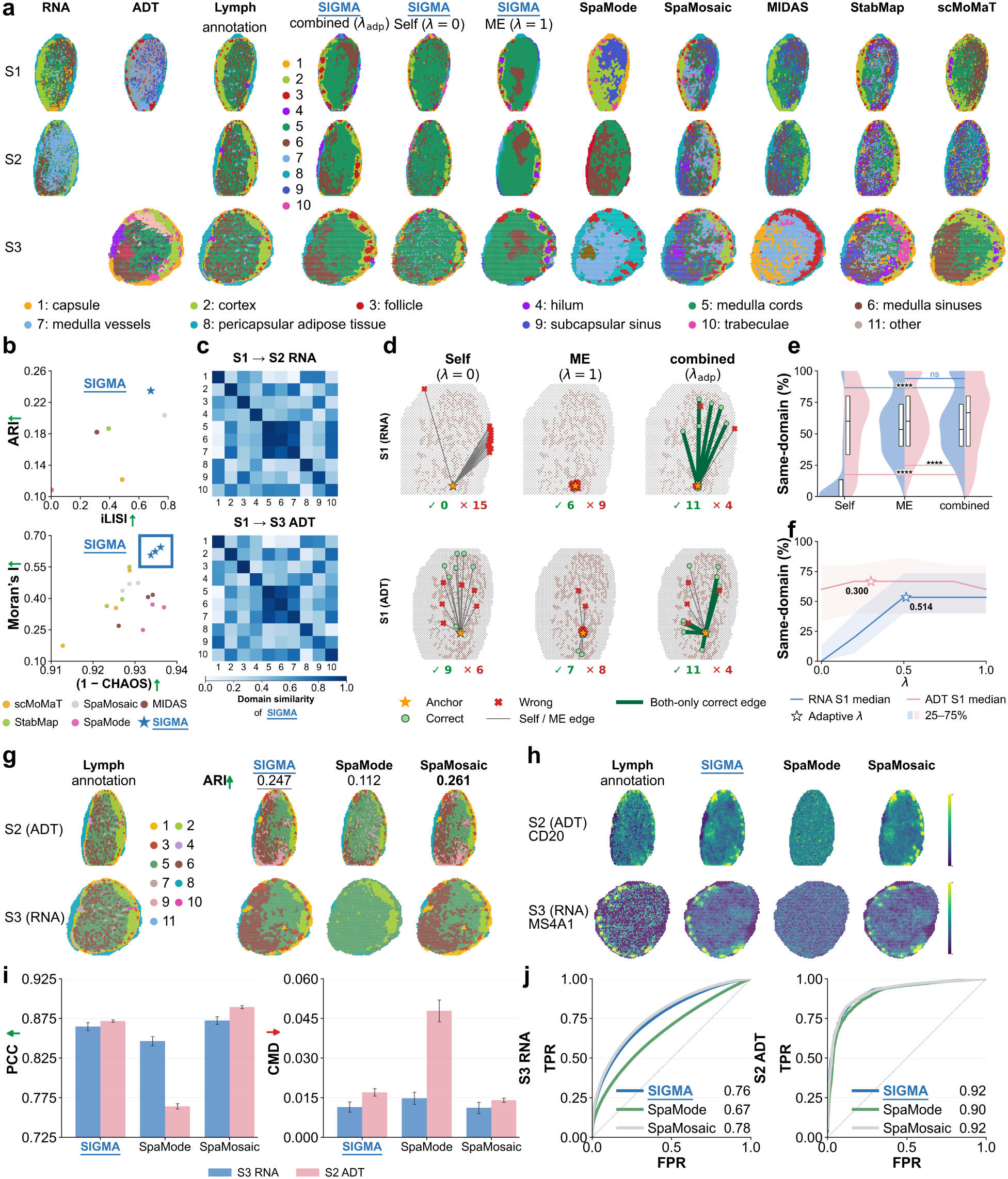
Application of SIGMA to mosaic integration of lymph-node spatial transcriptomic and proteomic data. **a**, Spatial domains identified by SIGMA with adaptive weights, self-only representations (*λ* = 0) and microenvironment-only representations (*λ* = 1), alongside state-of-arts methods, unimodal Leiden clustering and reference tissue annotations.**b**, Integration performance evaluated using ARI, iLISI, Moran’s I and 1 − CHAOS.**c**, Cross-section domain-similarity matrices for S1–S2 RNA and S1–S3 ADT representations.**d**, Neighborhoods of representative RNA and ADT anchors in S1 constructed using self-only, microenvironment-only and adaptively combined representations. Each neighborhood contains 15 neighbors; correct and incorrect connections indicate neighbors belonging to the same or a different annotated domain as the anchor, respectively. **e**, Distributions of same-domain neighbor proportions for self-only, microenvironment-only and adaptively combined representations in S1 RNA and ADT. ns denotes a nonsignificant difference.**f**, Same-domain neighbor proportions across microenvironmental weights (*λ*) for RNA and ADT in S1. **g**, Spatial domains identified by clustering ADT profiles imputed in S2 and RNA profiles imputed in S3 by SIGMA, SpaMode and SpaMosaic. **h**, Measured and imputed spatial profiles of the B-cell marker CD20 (encoded by *MS4A1*). **i**, Imputation accuracy of SIGMA, SpaMode and SpaMosaic evaluated using Pearson correlation coefficients (PCC, left) and CMD scores (right). **j**, ROC curves for RNA imputation in S3 (left) and ADT imputation in S2 (right).

Cross-section domain similarities further supported the preservation of tissue identities in the integrated representations. Both the S1–S2 RNA and S1–S3 ADT comparisons showed preferential correspondence between matching annotated regions (Fig. 3c). Related medullary compartments also exhibited appreciable similarity, indicating that the representations retained shared features alongside regional distinctions. These correspondences demonstrate that SIGMA connects tissue regions across sections without requiring paired RNA and protein measurements in every section.

The contribution of adaptively balancing intrinsic expression and microenvironmental context was evident from comparisons of self-only (*λ* = 0), microenvironment-only (*λ* = 1) and adaptively combined representations. For the representative RNA anchor in S1, adaptive integration recovered 11 same-domain neighbors out of 15, compared with zero and six for the self-only and microenvironment-only configurations, respectively. It also recovered the most same-domain neighbors for the illustrated ADT anchor (Fig. 3d). Across spots, the combined representation achieved the highest same-domain neighbor proportions for ADT; for RNA, it substantially improved over self-only representations and showed no significant difference from microenvironment-only representations (Fig. 3e). These neighborhood improvements were accompanied by more accurate anatomical partitions: self-only representations produced fragmented assignments, whereas microenvironment-only representations generated smoother domains but obscured tissue distinctions retained by adaptive integration (Fig. 3a). Consistently, adaptive integration achieved an ARI of 0.235, exceeding the self-only and microenvironment-only configurations at 0.193 and 0.143, respectively (Supplementary Fig. S11 and Supplementary Tables 5, 6 and 7). The weight-response curves further supported this balance between intrinsic and microenvironmental information: the learned weights for S1 RNA (0.514) and ADT (0.300) lay near the onset of peak or plateau neighborhood consistency (Fig. 3f and Supplementary Note 4). Together, these findings highlight SIGMA’s ability to combine complementary information to improve within-domain neighborhood consistency while preserving anatomical distinctions.

Beyond spatial domain identification, we evaluated missing-modality imputation by reconstructing ADT profiles in S2 and RNA profiles in S3. Clustering the profiles imputed by SIGMA yielded an ARI of 0.247 against the reference tissue annotations, compared with 0.112 for SpaMode and 0.261 for SpaMosaic (Fig. 3g). SIGMA recovered localized patterns of CD20 protein abundance in S2 and *MS4A1* transcript expression in S3, preserving the spatial distribution of this B-cell marker in both modalities (Fig. 3h). Across both imputation tasks, SIGMA achieved higher Pearson correlations and lower CMD values than SpaMode, with values close to those of SpaMosaic (Fig. 3i). The ROC curves for SIGMA and SpaMosaic also tracked closely, with both methods showing a clearer advantage over SpaMode for RNA than for ADT imputation (Fig. 3j).

### SIGMA integrates highly heterogeneous spatial multi-omics data for mouse embryo atlasing

To assess SIGMA’s capacity for complex mosaic integration, we assembled eight mouse embryonic sections spanning E11–E13, profiled using five technologies, spatial RNA–ATAC-seq, spatial Mux-seq, spatial ATAC-seq, spatial CUT&Tag and Spatial Hi-C-RNA [6,7,31,32,8]. Together, these sections encompassed six modalities—RNA, ATAC, H3K27ac, H3K27me3, H3K4me3 and Hi-C—with heterogeneous combinations of multimodal and single-modality measurements (Fig. 4a,b). Supplementary Note 5 and Supplementary Tables 8 and 9 describe the section-level design, including the E11.5 spatial RNA–Hi-C section (Supplementary Table 10). Despite the absence of a universally shared modality, overlapping modalities connected the entire collection, allowing sections without a shared modality to be linked through intermediate datasets. This setting poses substantial integration challenges, requiring the reconciliation of technical and developmental variation while establishing tissue correspondences across transcriptional, chromatin accessibility, histone modification and three-dimensional genome profiles. As SpaMode’s available implementation could not accommodate this configuration, we compared SIGMA with SpaMosaic, MIDAS, StabMap and scMoMaT.

**Fig. 4:**
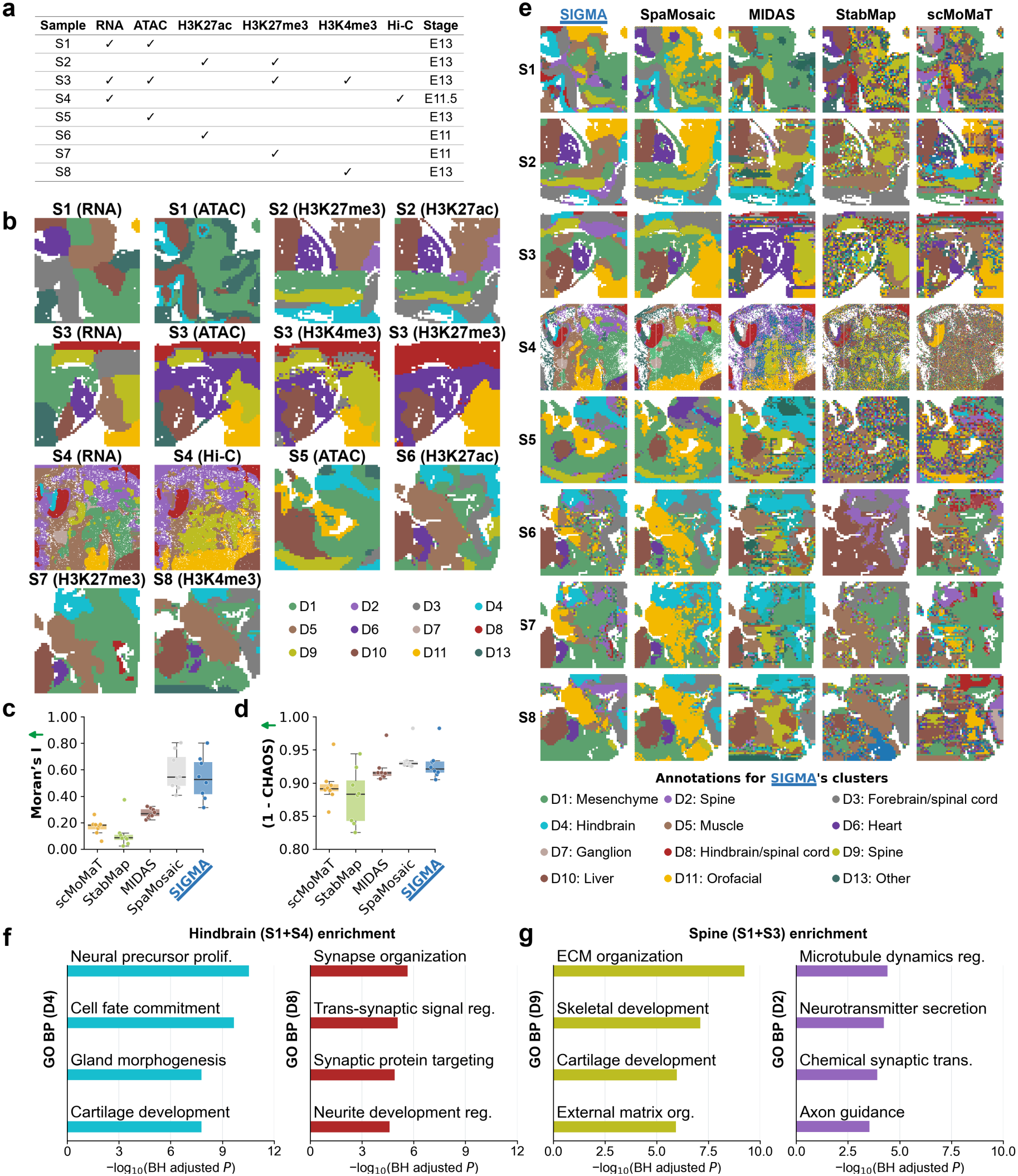
Application of SIGMA to mosaic integration of mouse embryonic spatial multi-omics data. **a**, Developmental stage and modality coverage of the eight embryonic sections. **b**, Modality-specific spatial clusters obtained by Leiden clustering across sections profiled with the corresponding modality. **c**,**d**, Spatial coherence of domain assignments across eight sections, evaluated by Moran’s I (**c**) and 1 − CHAOS (**d**). Each point represents one section. **e**, Spatial domain assignments from five integration methods across S1–S8. The legend gives the anatomical annotations for SIGMA domains, including paired subdomains in the hindbrain (D4 and D8) and spine region (D9 and D2). **f**,**g**, Gene Ontology (GO) biological processes enriched among subdomain-associated genes in the hindbrain (**f**, D4 and the hindbrain portion of D8) and developing spine region (**g**, D9 and D2 in S1 and S3). Bar lengths indicate − log_10_(adjusted *P* value).

We assessed the spatial coherence of the integrated domains using Moran’s I and 1 − CHAOS (Fig. 4c,d and Supplementary Tables 11 and 12). SIGMA ranked among the top two methods on seven of eight sections for each metric. It achieved the highest Moran’s I on S1, S2 and S5 (0.548, 0.684 and 0.425, respectively) and closely matched SpaMosaic on S4 RNA–Hi-C section (0.803 versus 0.804). For 1 − CHAOS, SIGMA ranked first on S2 (0.9319 versus 0.9317 for SpaMosaic) and second on six sections.

The spatial maps showed where these differences arose (Fig. 4e). Both SIGMA and SpaMosaic recovered recognizable tissue structures. Supplementary Fig. S12 shows the corresponding cluster and section embeddings. MIDAS produced horizontal bands in parts of S3 and S5–S8, while StabMap and scMoMaT yielded fragmented domain assignments in S4 and S5. SIGMA further resolved two hindbrain subdomains in S1 and S4. GO biological process enrichment profiles were consistent with radial glial and neural progenitor programs in D4 and neuronal differentiation in the hindbrain portion of D8 (Fig. 4f). In the developing spine region, SIGMA distinguished two adjacent subdomains across S1–S3. GO enrichment analysis supported a vertebral cartilage identity for D9 through terms related to cartilage development and extracellular matrix organization. GO enrichment for axon guidance and synaptic signaling identified D2 as a neuron-associated subdomain within the developing spine region (Fig. 4g). Supplementary Fig. S13a–e provides additional spatial marker maps and GO biological process enrichment results for these embryo analyses.

### SIGMA resolves the CA pyramidal cell layers in adult mouse brain spatial RNA–Hi-C data

We further evaluated SIGMA on an adult mouse brain dataset generated using Spatial Hi-C-RNA [8], a recently developed technology that jointly profiles gene expression and three-dimensional genome organization at 20-μm spatial resolution. This dataset provided an opportunity to assess integration with the largely unexplored spatial Hi-C modality. We compared SIGMA with SpaMode, SpaMosaic, SpatialGlue, spaMultiVAE and a feature-concatenation baseline, alongside unimodal Leiden clustering of RNA and Hi-C (Fig. 5a). SIGMA recovered spatial domains in close agreement with the reference brain annotation and ranked among the top-performing methods across all evaluated metrics (Supplementary Fig. S14). Native clusters and a separate concatenation-based CellCharter comparison are shown in Supplementary Figs. S15 and S16.

**Fig. 5:**
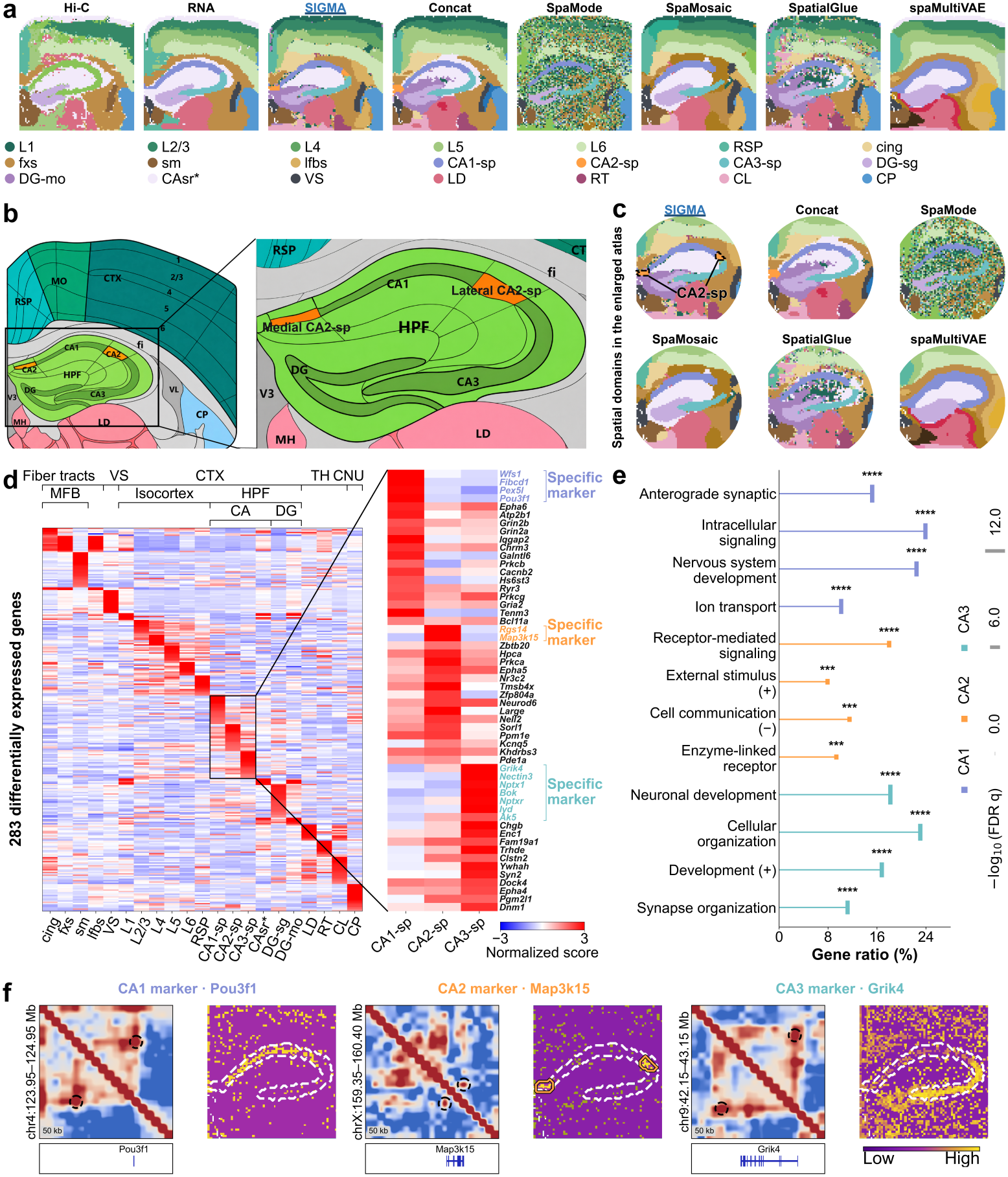
Application of SIGMA to adult mouse brain spatial RNA–Hi-C data. **a**, Spatial domains identified by SIGMA and competing integration methods, alongside unimodal Leiden clustering of RNA and Hi-C. **b**, Mouse brain anatomical reference from the Allen Brain Atlas, with an enlarged view of the hippocampal formation (HPF). **c**, Enlarged views of hippocampal domain assignments obtained by each integration method. SIGMA delineates CA1–CA3 subdomains along the curved CA pyramidal layer, including two CA2 locations corresponding to the anatomical reference. **d**, Heatmap of 283 differentially expressed genes across spatial domains identified by SIGMA, with an enlarged view of expression patterns in CA1-sp, CA2-sp and CA3-sp. Subfield-specific marker gene names are highlighted in their corresponding domain colors. **e**, Gene Ontology (GO) biological process enrichment analysis of subfield-associated genes in CA1-sp, CA2-sp and CA3-sp. Horizontal line lengths indicate gene ratios, and rectangle heights represent −log_10_(q values). Asterisks denote enrichment significance. **f**, *Local chromatin contacts and spatial RNA expression at pyramidal-layer marker loci. Hi-C contact maps and gene models are shown alongside spatial RNA expression for Pou3f1* (CA1-sp), *Cacng5* (CA2-sp) and *Grik4* (CA3-sp). Dotted circles mark focal off-diagonal contact peaks. Scale bars, 50 kb.

To assess anatomical fidelity at a finer scale, we used the Allen Mouse Brain Atlas as a reference for domain locations and boundaries (Fig. 5b) [33]. Within the hippocampal formation (HPF), we focused on the pyramidal cell layer (stratum pyramidale, sp) of each of the three CA fields, designated CA1-sp, CA2-sp and CA3-sp. In the corresponding coronal plate, CA1-sp forms a long arc flanked by two short segments of CA2-sp (Fig. 5b). At this level along the septotemporal axis, the coronal plane intersects both the medial and lateral portions of CA2-sp. Farther caudally, the medial portion recedes and the lateral portion persists between CA1-sp and CA3-sp [34]. Neither unimodal map resolved all three pyramidal-layer domains (Fig. 5a). Several integration methods traced the CA1-sp and CA3-sp territories. Concatenation method also delineated a medial CA2-sp-like patch, but none of the comparators clearly assigned both atlas-defined CA2-sp segments to the same domain (Fig. 5c). SIGMA gave the closest visual match to this arrangement, recovering both CA2-sp segments, the intervening CA1-sp arc and the lateral transition to CA3-sp.

Differential expression analysis supported all three pyramidal-layer assignments (Fig. 5d and Supplementary Fig. S17). CA1-sp preferentially expressed *Wfs1* and *Fibcd1*, established markers of CA1 pyramidal neurons, together with *Pex5I* and *Pou3f1* [35,36]. In CA2-sp, *Rgs14* and *Map3k15* were enriched relative to both neighbouring pyramidal-layer domains, consistent with their localization to CA2 pyramidal neurons in independent anatomical mapping studies [35,37]. CA3-sp was enriched for *Grik4*, which has been used to genetically target CA3 pyramidal neurons [38], alongside *Nectin3, Nptxr1, Bok, Nptxr, Iyd* and *Ak5*. Gene Ontology enrichment extended these distinctions to the biological processes represented among the differentially expressed genes (Fig. 5e). CA1-sp-associated genes were enriched for synaptic signalling, intracellular signalling and ion transport, consistent with the receptor-dependent plasticity described in CA1 pyramidal neurons [39]. In CA2-sp, enriched terms included receptor-mediated signalling and regulation of responses to external stimuli, consistent with the distinctive regulation of postsynaptic signalling and plasticity in CA2 pyramidal neurons [40]. CA3-sp-associated genes emphasized neuronal development, cellular organization and synapse organization. The synaptic component is compatible with the recurrent excitatory connectivity of CA3 pyramidal neurons [41].

To examine the chromatin context of subfield-enriched expression, we compared spatial RNA profiles with local Hi-C contact maps for one marker from each pyramidal-layer domain (Fig. 5f). Pou3f1 expression followed the CA1-sp arc, and Grik4 expression was strongest along CA3-sp. Cacng5 showed a more restricted pattern, with local expression maxima near both atlas-defined CA2-sp segments, consistent with its reported enrichment in dorsal CA2 pyramidal neurons [37]. Each of the three marker loci overlapped one anchor of a chromatin loop, visible as a focal off-diagonal peak in the corresponding Hi-C map. Together, the RNA and Hi-C profiles link layer-enriched marker expression to local chromatin looping at all three loci. Within CA2-sp, the spatial localization of Cacng5 adds anatomical specificity to the domain-level enrichment of Rgs14 and Map3k15, supporting SIGMA’s assignment of both spatially separated segments to the CA2 pyramidal cell layer. A comparison on the second adult brain section is shown in Supplementary Fig. S18 and Supplementary Table 13.

## Methods

### Data preparation and data preprocessing

#### Simulated datasets

Following the spatial factor-based design of SpaMosaic [22], spatial patterns were represented by non-negative factor activities **F**^(*s,m*)^ and modality-specific feature loadings **W**^(*s,m*)^. Expected counts were expressed as

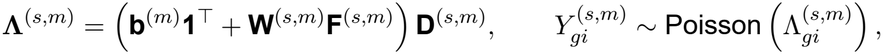

where columns represent spots, **b**^(*m*)^ denotes background expression, and **D**^(*s,m*)^ contains library-size scaling factors where applicable. Spatial factors encoded domain layouts and, in the paired simulations, smooth spatial gradients. Modality-specific loadings and signal strengths provided complementary RNA and ADT patterns. Batch effects in the mosaic simulations were introduced through section-specific changes in molecular signal intensities.

Both modalities were generated using Poisson sampling. RNA counts were additionally subjected to independent dropout,

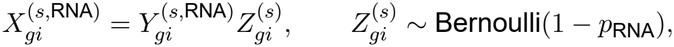

whereas ADT counts received no additional dropout. RNA and ADT also differed in their background levels, feature loadings and signal-scaling parameters. We evaluated both paired and mosaic simulations; their detailed designs, parameter settings and provenance are provided in Supplementary Note 1.

#### Real datasets

The human lymph-node dataset included measurements deposited under GSE263617 [10]. Mouse embryo datasets were obtained from GSE205055 [6], GSE263333 [7], GSE171943 [31] and GSE165217 [32]. The adult mouse brain spatial RNA–Hi-C dataset was obtained from GSE311199 [8]. Section-level metadata and modality configurations are provided in Supplementary Note 5.

#### Data preprocessing

To enable fair comparisons with consistent inputs, all spatial multi-omics datasets were processed using a standardized preprocessing pipeline across the benchmarked methods.

#### RNA

Genes detected in fewer than 10 spots were excluded. Counts were normalized to 10,000 per spot and log1p-transformed. Up to 2,000 highly variable genes were selected from the raw count layer using the Seurat v3 method [42], accounting for section labels when available.

#### ADT

Protein features detected in fewer than three spots were excluded. Non-negative count inputs were CLR-transformed [10] and standardized to construct the protein abundance matrix; CLR transformation was skipped when negative values were detected. PCA retained up to 50 components, capped at one fewer than the number of retained proteins, while the full standardized protein matrix was preserved.

#### ATAC and histone modifications

Peaks detected in fewer than three spots were excluded. Each modality was independently transformed using term frequency–inverse document frequency (TF–IDF), followed by latent semantic indexing (LSI) [43]. The target LSI dimensionality was specified by n_top_genes (default: 2,000).

#### Hi-C

Chromatin interaction matrices were processed using Fast-Higashi v0.1.1a0 [44] at 500-kb genomic resolution, with internal quality control and representation propagation to lower-quality spots. The resulting embeddings were L2-normalized and standardized feature-wise, yielding 256 dimensions for further analysis.

### Framework of SIGMA

Consider *S* tissue sections and *M* molecular modalities. For section *s* ∈ {1, …, *S*}, let *n*^(*s*)^ denote the number of spatial locations, *O*^(*s*)^ ⊆ {1, …, *M*} the observed modalities and *p*^(*s,m*)^ the number of features for modality *m*. The input is 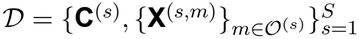, where 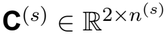 holds the spatial coordinates and 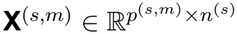 is one observed feature block. Each column represents a spot and each row a feature or coordinate. Paired modalities share the same spot order, and features are matched and ordered consistently across sections within each modality before joint PCA. Fig. 1a illustrates feature construction using Hi-C from section *S*_1_. Fig. 1b illustrates integration across three sections, with 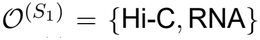, 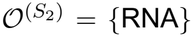 and 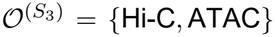. A missing block is omitted from *O*^(*s*)^, not filled with zeros. The same (*s, m*) indexes the neighborhood features and *λ*^(*s,m*)^ below. Supplementary Table 8 uses these symbols for the real cohorts and does not repeat this drawing.

### Microenvironment features

To represent the local microenvironment, we augment each spot’s self features with a weighted neighborhood mean (Mean) and an azimuthal Gabor feature (AGF), following BANKSY [27]. For spot *i* in section *s*, let 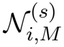 and 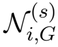 contain its *k*_*M*_ and *k*_*G*_ nearest spatial neighbors, respectively, excluding the spot itself. The non-negative distance-decay weights 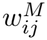 and 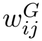 are normalized to sum to one over their respective neighborhoods. For these weights and the angle *θ*_*ij*_, section dependence is suppressed for readability; all quantities are calculated within the same section.

Let 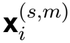 denote the column vector of preprocessed molecular features for spot *i*. The Mean and AGF column vectors are

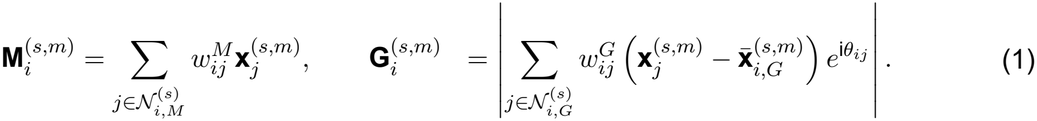

Here, *θ*_*ij*_ is the angle from spot *i* to neighbor *j*, i is the imaginary unit, and 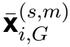 is the mean feature vector of the AGF neighbors of spot *i*. The modulus is applied element-wise. 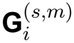 is gauged. A common in-plane rotation of the section adds one phase *e*^i*ϕ*^ to every *θ*_*ij*_. That phase factors out of the complex sum, and the modulus cancels it, so **G**^(*s,m*)^ does not depend on the arbitrary orientation of the coordinate frame. The gauge removes that global rotation; it does not remove local angular contrast. We use *k*_*G*_ = 2*k*_*M*_ because estimating angular variation requires denser local sampling than estimating the neighborhood mean. Collecting these vectors as columns gives 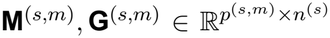. Self, Mean and AGF are standardized row-wise across spots, separately within each observed section–modality block, before the mixing weights are applied.

### Adaptive self–microenvironment weighting learning

A section score *λ*^(*s,m*)^ is computed for every section that contains modality *m*. For calibration, features are standardized across spots with valid coordinates within a modality and reduced by truncated singular value decomposition. Section-level scores are then computed separately in this shared calibration space (Supplementary Note 6). Let 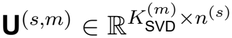 be the low-dimensional self representation, with each component centered across spots, and 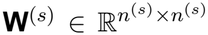 the row-normalized spatial adjacency. The entry 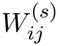 weights neighbor *j* for target spot *i*. With 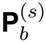 an *n*^(*s*)^ × *n*^(*s*)^ within-section permutation matrix acting on residual spot columns, the neighborhood field and the explained-variation score are

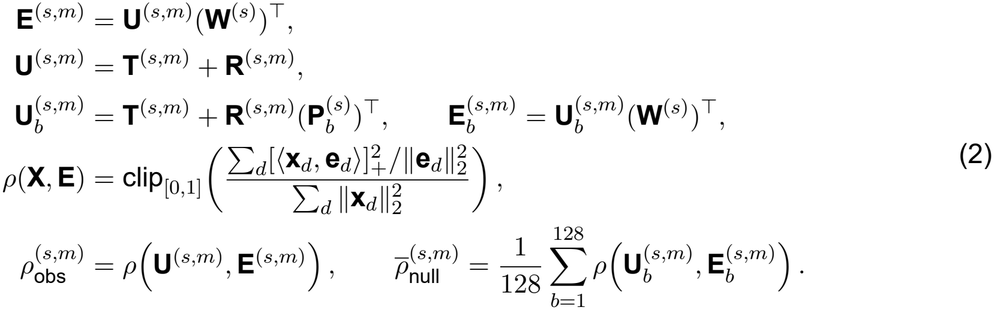

In *ρ*(**X, E**), **x**_*d*_ and **e**_*d*_ denote the centered component rows of its matrix arguments. A component with a nonpositive inner product or zero neighborhood variance contributes zero; blocks without self variance are excluded. Each row is recentered across spots before scoring the observed or permuted matrices. The coordinates of the section are scaled to *u, v* ∈ [−1, 1], and **T**^(*s,m*)^ is the projection of **U**^(*s,m*)^ onto the orthonormalized basis of {1, *u, v, u*^2^, *uv, v*^2^}. The trend is held fixed and only **R**^(*s,m*)^ is permuted, so each null score is the same *ρ* applied to the permuted field. The section score is the clipped excess of the observed score over that null:

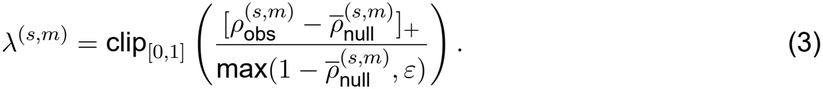

Here, *ε* is a numerical stability constant and [·]_+_ retains the positive part. Each observed section-modality block uses its own *λ*^(*s,m*)^. In implementation, each coefficient is restricted to [10^−4^, 1 − 10^−4^] before feature scaling. This coefficient controls the relative weighting of spot-specific and microenvironmental variation in the augmented representation(The detailed explanantion can be found in Supplementary Note 6).

Following the feature-weighting construction of BANKSY [27], the squared Euclidean distance in the augmented space can be decomposed into weighted self and microenvironmental contributions. For two spots (i) and (j) within the same section–modality block,

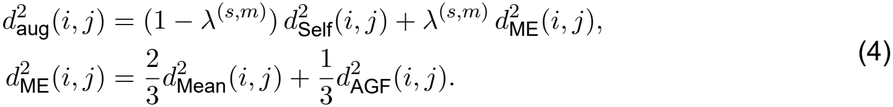

The component distances are calculated from feature-wise standardized representations. Thus, 1 − *λ*^(*s,m*)^ and *λ*^(*s,m*)^ specify the adaptive contribution weights assigned to self and microenvironment. The microenvironment comprises two complementary components: Mean and the gauged AGF. Their squared-weight coefficients follow a fixed 2:1 ratio, as in BANKSY [27], prioritizing local composition while retaining complementary angular information.

Returning to the full preprocessed feature space, each row of Self, Mean and AGF is standardized across spots within its section-modality block. The standardized matrices, denoted by tildes, are concatenated vertically along the feature dimension:

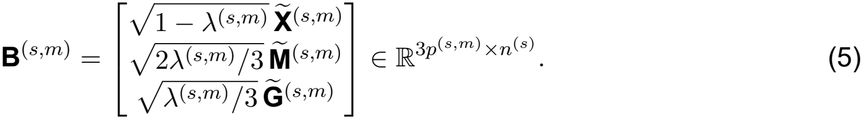

For each modality, the augmented matrices are concatenated horizontally across observed sections and projected onto a shared PCA basis, treating columns as spot observations. This yields the column vector 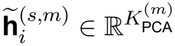 for each spot as input to its modality-specific encoder.

### Multimodal variational representation learning

Each observed modality is encoded as a Gaussian expert. A product of experts combines the experts that are present at a spot with a standard normal prior; a missing modality contributes no factor [28]. Samples from the fused posterior are decoded to the continuous input representations of the observed modalities. Let *i* index spots, O_*i*_ the modalities observed at spot *i*, and 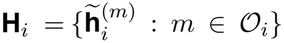. The training objective combines variational reconstruction and regularization [45], maximum mean discrepancy (MMD) [46], mutual nearest neighbor (MNN)-based anchoring [47] and contrastive learning [48]:

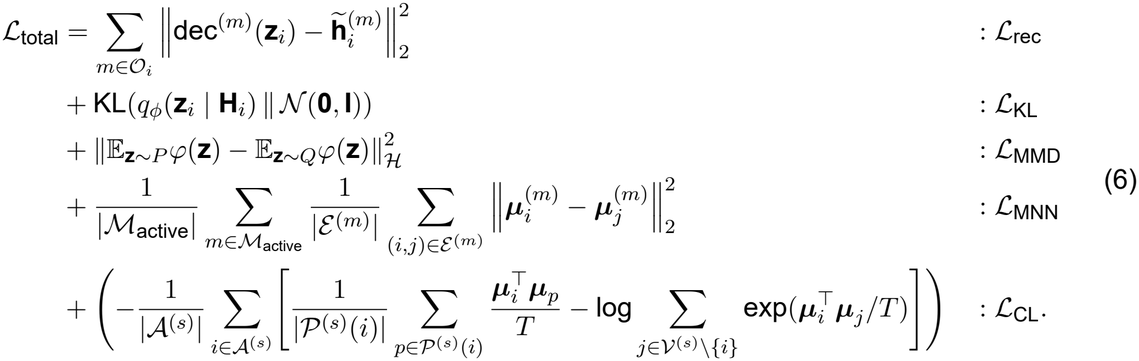

**z**_*i*_ is one draw from the fused posterior at spot *i*. 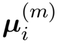 is the mean of the Gaussian expert for modality *m* at that spot. *ℰ* ^(*m*)^ is the set of cross-section anchor pairs used for modality *m*, which may be horizontal (the same modality in two sections) or diagonal (two modalities linked through a shared gene space). **H**_*i*_ collects the observed PCA features 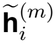. *P* and *Q* are two expert distributions compared by maximum mean discrepancy, and *φ* is the kernel map. *T* = 0.1 is the contrastive temperature. *A*^(*s*)^, *P*^(*s*)^(*i*) and *V*^(*s*)^ are the anchors, their positive views, and the other views in section *s*.Supplementary Notes 6 and 8 describe how the anchors are constructed, how the kernel feature map is defined, and how empty sums are handled. The run-specific loss coefficients are also reported there, and Eq. (6) omits the positive dataset-specific multipliers of its five loss terms. After optimization, the mean of the fused variational posterior is the integrated representation of each spot.

### Benchmarking metrics for integration

Integration performance was evaluated using complementary measures of domain recovery, cross-section mixing and spatial organization. Domain recovery was assessed using the adjusted Rand index (ARI) [49] and NMI [50]. Cross-section mixing was assessed using iLISI [51], rescaled to the interval [0, 1]. Spatial organization was evaluated using Moran’s I [52] and CHAOS [53]. Moran’s I was calculated for binary domain indicators on a six-nearest-neighbor spatial graph and averaged across valid domains. CHAOS measured within-domain nearest-neighbor distances using section-standardized spatial coordinates. Higher agreement scores, iLISI and Moran’s I, and lower CHAOS, indicated better performance in their respective evaluation dimensions. Spatial metrics were calculated separately within each section and summarized across sections. Detailed metric definitions and implementation settings are provided in Supplementary Note 7.

### Benchmarking methods

Vertical integration was benchmarked against SpaMode [23], SpaMosaic [22], MIDAS [21], SpatialGlue [10] and spaMultiVAE [17]. Mosaic integration was benchmarked against SpaMode [23], SpaMosaic [22], MIDAS [21], StabMap [20] and scMoMaT [19]. Supplementary Notes 8 and 9 and Supplementary Tables 14 and 15 provide additional implementation and comparator details. The settings below describe documented runs.

#### SpaMode

SpaMode [23] combines graph-based variational modeling with disentangled multi-modal experts (official code). The mosaic used the HT workflow with maximum training epochs of 1,000, 1,000 and 300 for S1-S3, respectively, with early stopping enabled. The brain run used a 64-dimensional representation, AdamW with a learning rate of 5 x 10^-4, a maximum of 100 epochs and early-stopping patience of 10. Reconstruction weights were 1 and 1, with bi, adversarial, KL and mixture-of-experts weights of 1, 0.1, 10^-6 and 100, respectively.

#### SpaMosaic

SpaMosaic [22] integrates spatial and cross-section neighbor graphs using graph encoding, contrastive learning and reconstruction (official code). Using WLGCN, the number of neighbors within and across slices is set to 10, graph weight is 0. 8, learning rate is 0. 01, and the number of training iterations is 100. Temperature was 0.01 for lymph-node and embryo runs, and 0.1 for the simulation-transfer and brain runs. Lymph-node and embryo notebooks selected 10,000 RNA features; embryo epigenomic inputs retained up to 50,000 features per modality. The embryo configuration additionally enabled one-step input smoothing, asymmetric neighbor selection with threshold 0.8 and outlier removal with contamination 0.5.

#### MIDAS

MIDAS [21] performs probabilistic mosaic integration using a variational information-bottleneck framework (official code; mosaic tutorial). Independent mosaic-simulation and lymph-node/embryo reruns used scmidas version 0.3.0, a 32-dimensional biological representation, batch size 256 and 60 or 50 epochs, respectively. The latter runs used a two-dimensional technical representation and feature limits of 10,000 for RNA and 100,000 for epigenomic modalities. The brain run used 300 epochs.

#### SpatialGlue

SpatialGlue [10] uses dual attention to combine spatial and molecular information within and across paired modalities (official code). The brain run used 600 epochs, a 64-dimensional latent representation, three spatial neighbors and 20 feature-space neighbors. Inputs were the source-provided continuous representations.

#### spaMultiVAE

spaMultiVAE [17] combines variational autoencoding with Gaussian-process spatial modeling (official code). The brain implementation retained the spatial GP and variational structure but used unconstrained decoder outputs and MSE reconstruction for both modalities. It used two GP and 18 nonspatial latent dimensions, 100 grid inducing points, AdamW with learning rate 0.005 and weight decay 10^-6, and batch size 512. Coordinates were scaled to [0, 20]. Training stopped after 664 epochs under a 1,000-epoch limit and patience of 100; the best checkpoint was epoch 564.

#### scMoMaT

scMoMaT [19] uses matrix tri-factorization to integrate mosaic datasets with partially shared features (official tutorial). The mosaic reruns used 50 factors, 4,000 iterations, batch fraction 0.1, learning rate 0.01 and regularization weight 0.01, retaining up to 1,000 shared features per modality.

#### StabMap

StabMap [20] constructs shared representations by traversing feature-overlap relationships between datasets (official code and tutorials). The mosaic reruns used ncomponentsReference = 50, ncomponentsSubset = 50 and maxFeatures = 1,000. Reference datasets were S1 for lymph-node and simulation inputs and SRA for embryo inputs.

### Differential expression analysis and GO enrichment analysis

Differential expression was assessed using pairwise and one-versus-rest Mann–Whitney U tests [54], together with an omnibus Kruskal–Wallis test [55] across regions. P values were adjusted using the Benjamini–Hochberg procedure [56]. Strict domain-specific markers were required to show significant enrichment relative to each of the other regions, with FDR <0.05, log_2_ fold change ≥0.25 and a target-domain detection rate ≥0.10.

GO Biological Process and KEGG pathway enrichment analyses used spatial RNA profiles from two pairs of mouse embryonic domains. The hindbrain comparison used D4 and D8 in S1 (E13.5) and S4 (E11.5), and the spine comparison used D9 and D2 in S1 and S3 (both E13.5). Genes upregulated in each domain relative to its paired domain were tested for over-representation using a one-sided hypergeometric test implemented in SciPy (version 1.13.1). P values were adjusted separately for each domain and gene-set library using the Benjamini–Hochberg procedure. For the adult mouse brain, GO Biological Process enrichment was assessed separately for CA1, CA2 and CA3 using spatial RNA profiles from the 6,275-spot brain_r1 RNA–Hi-C section (GSM9320917) and the g:Profiler web API for Mus musculus. Supplementary Note 8 details the gene selection and enrichment settings.

### Implementation and reproducibility

The implementation uses AnnData and the Scanpy ecosystem [57]. The multiview variational backbone follows the approaches of Wu and Goodman [28] and Lotfollahi et al. [58]. For the analyses detailed in Supplementary Note 8, the integrated representation was clustered using an EEE Gaussian mixture model implemented in mclust [59]. The contrastive objective follows supervised and multiview contrastive learning [48,60]. Run-specific settings are provided in Supplementary Note 8.

## Discussion

Spatial omics technologies characterize tissue sections across diverse molecular layers, providing complementary views of cellular states and biological processes. Integrating these profiles with spatial information reveals how molecular heterogeneity relates to tissue organization and function. The contribution of local spatial context can vary across modalities and sections. In this work, we presented SIGMA, a framework that adaptively incorporates microenvironment features into multimodal representation learning. Through adaptive micro-environment assembly (AMEA), SIGMA computes neighborhood means and azimuthal Gabor features (AGF) from spatial neighbors to capture local molecular composition and angular variation. A trend-preserving randomized reference calibrates the balance between these microenvironment features and each spot’s own molecular features separately for each observed section–modality pair. The multimodal variational autoencoder (MVAE) combines product-of-experts fusion of observed modalities with distributional alignment, cross-section anchoring and within-section contrastive learning. Cross-section anchors can be constructed within a shared modality or across modalities represented in a common gene space. Together, these components enable integration across heterogeneous modality configurations while accounting for both intrinsic molecular signals and neighborhood context.

Building on this framework, SIGMA enables spatial domain identification and missing-modality imputation across diverse integration settings. In simulations, SIGMA recovered fine-scale domains supported by different modalities and maintained spatial coherence across mosaic datasets with varying noise and spatial signal. Ablation experiments showed that combining AMEA and MVAE improved domain recovery and spatial autocorrelation relative to either component alone. In lymph-node data, fixed-weight comparisons showed that adaptive weighting improved anatomical domain recovery, with gains in same-domain neighborhood consistency that differed between RNA and protein profiles. SIGMA also imputed missing RNA and protein profiles and recovered localized patterns of *MS4A1* expression and CD20 abundance. For more complex mosaic integration, SIGMA jointly analyzed eight mouse embryonic sections spanning E11–E13, profiled with five technologies across six partially overlapping modalities. The recovered hindbrain and developing spine subdomains showed distinct functional enrichment profiles that supported their biological interpretation. Application to adult mouse brain spatial RNA–Hi-C data further demonstrated SIGMA’s adaptability to chromatin-conformation measurements. The integrated domains followed the CA1–CA3 pyramidal cell layer and recovered both atlas-defined CA2 segments, with support from subfield-enriched marker expression. Together, these results illustrate how integration across complementary molecular layers can resolve fine-scale tissue organization in heterogeneous spatial multi-omics datasets.

Several future directions could further broaden SIGMA’s applicability. First, extending the framework to spatial metabolomic profiles and histological images could provide complementary information about tissue function and organization. Second, establishing cross-modal correspondences where a reliable common feature space is unavailable could extend diagonal alignment to a wider range of unpaired datasets. Integrating single-cell data with spatial omics could further refine the cellular interpretation of spatial domains and help assign candidate locations to cells profiled without spatial coordinates. Third, learning the relative contributions of neighborhood means and AGF and incorporating multiscale neighborhoods could better capture microenvironmental organization across tissues and spatial resolutions. Finally, improving the efficiency of neighborhood feature construction, weight calibration and model training could facilitate analysis of larger datasets with more tissue sections, supporting the construction of spatial multi-omics atlases.

## Data availability

The source human lymph-node spatial RNA–protein data are publicly available from the Gene Expression Omnibus (GEO) under accession GSE263617. Processed datasets associated with the SpaMosaic benchmarks are available through Zenodo under DOI 10.5281/zenodo.18946723. The source mouse embryo datasets are available from GEO under accessions GSE165217 for spatial-CUT&Tag, GSE171943 for spatial-ATAC-seq, GSE205055 for spatial epigenome–transcriptome co-profiling and GSE263333 for spatial-Mux-seq. The spatial Hi-C–RNA data, which provide the adult brain section and the E11.5 RNA–Hi-C embryo section, are available from GEO under accession GSE311199. The SIGMA source code and simulation outputs generated in this study will be deposited in a stable public repository before submission.

## Code availability

The SIGMA source code and simulation outputs generated in this study will be deposited in a stable public repository before submission.

